# Volcanogenic charcoal sheds light on Ordovician life on land

**DOI:** 10.64898/2026.12.04.771373

**Authors:** Erik Tihelka, Jan A. I. Hennissen, Max Page, Paula F. Wilson, Mark A. Williams, Adel El-Turke, Chenyang Cai, Li Tian, Yizhou Huang, Thijs R. A. Vandenbroucke, Benjamin J. W. Mills, Jakob Vinther

## Abstract

The colonisation of land transformed Earth’s surface, yet the pre-Silurian fossil record of terrestrial organisms is limited to dispersed spores and rare fragments, long after terrestrialisation in the Cambrian–Ordovician implied by molecular clocks. We report charcoalified microfossils from volcaniclastic rocks of the Upper Ordovician (~453–450 Ma) Seathwaite Fell Sandstone Formation, England. They are the oldest known charcoal, extending its fossil record by ~21 million years. Charring beneath hot volcanic ash preserved the fossils in three dimensions and requires that the source organisms were exposed subaerially when buried, and hence lived on land. The assemblage is dominated by Morphotype 1, whose axes comprise a coherent strand of elongate, perforated cells enclosed by box-like cells, all only 0.7–2.2 µm wide. Its affinity remains unresolved, possibly allied with nematothalloids and nematophytes, stem-group land plants or an extinct lineage. Either way, it shows that organisms with differentiated tissues occupied Ordovician land surfaces, providing direct fossil support for the cryptogamic ground covers invoked in models of Ordovician weathering and cooling.

## INTRODUCTION

The early history of life on land is obscured by an incomplete fossil record. The earliest unequivocal body fossils of land plants, fungi, possible lichens, and problematic nematophytes and prototaxoids date back to the early- to mid-Silurian (Libertín *et al*., 2018; Smith, 2016), although fragments of land-plant sporangia containing cryptospores (Wellman, Osterloff, and Mohiuddin, 2003) and other phytodebris (Salamon *et al*., 2018) are known from the Upper Ordovician. Meanwhile, molecular clock analyses imply a substantially older Cambrian–Ordovician origin for land plants and terrestrial arthropods (Morris *et al*., 2018; Lozano-Fernandez *et al*., 2016). Bridging this ~80 Myr gap in the fossil record is challenging, owing to the relative scarcity of known fossiliferous terrestrial sediments (Wellman and Strother, 2015), or our inability to recognise them.

Here, we report on Upper Ordovician terrestrial microfossils from the Seathwaite Fell Sandstone Formation outcropping in the Lake District of England, preserved with exceptional fidelity as charcoal (hereafter, the Borrowdale charcoal). The dominant organism, Morphotype 1, has axes built of differentiated tissues, yet its cells are only 0.7–2.2 µm wide—smaller than those of almost any eukaryote, but organised into tissues more complex than the simple filaments formed by multicellular prokaryotes. These fossils are the oldest known charcoal, extending its record by ~21 Myr, and provide a rare direct window onto Ordovician life on land.

## GEOLOGICAL SETTING AND AGE

The fossiliferous beds belonging to the Seathwaite Fell Sandstone Formation of the Borrowdale Volcanic Group (BVG) are exposed in a stream section along Ruddy Gill, approximately 750 m SSE of Stockley Bridge below the summit of Seathwaite Fell in the Lake District, England (Figs S1A and S1B). As a whole, the Seathwaite Fell Sandstone consists of volcaniclastic sandstone, breccias and tuffaceous mudstone intercalated with pyroclastic lithofacies (Fig. 1A), recording shallow lacustrine and fluvial sedimentation within a caldera lake affected by intermittent volcanism (Millward *et al*., 2000; Kneeler and McConnell, 1993; Brown, Kokelaar, and Branney, 2007). A lacustrine, fluvial and locally littoral palaeoenvironment of the BVG has been inferred by the presence of subaerial structures such as mudcracks (Branney, 1988) as well as the conspicuous absence of marine fossils or bioturbation through the well-exposed 6 km thick volcaniclastic-dominated sedimentary package, although intermittent marine influence has been suggested for some formations within the BVG (Shillito and Davies, 2019). The underlying Crinkle Tuff has been radiometrically dated to 452.8 ± 0.7 Ma (Millward and Evans, 2003), while zircon dates from other tuffs in the BVG likewise cluster between ~453 and 450 Ma (Molyneux *et al*., 2023). Chronostratigraphically, the volcanics of the BVG have been attributed to the Caradoc (latest Sandbian–early Katian) (Molyneux *et al*., 2023). Our own detrital zircon U-Pb dating of the fossiliferous horizon yielded a youngest grain age of 456.6 ± 11.0 Ma (2*σ*), a maximum depositional age (Figs S1D and S1H) consistent with this assignment. An assemblage of poorly preserved acritarchs has been reported from the base of the Seathwaite Fell Sandstone exposed elsewhere in the Lake District (Millward *et al*., 2000). These acritarchs may indicate a marine influence, although their poor preservation means they could equally be redeposited; a paralic setting for the Seathwaite Fell Sandstone therefore cannot be excluded. This does not affect the terrestrial origin of the charcoal: charring requires subaerial exposure at the time of heating, so charcoal records land-dwelling organisms regardless of where it was finally deposited, as for Silurian charcoal in marine-influenced strata (Glasspool, Edwards, and Axe, 2004).

**FIG. 1.**
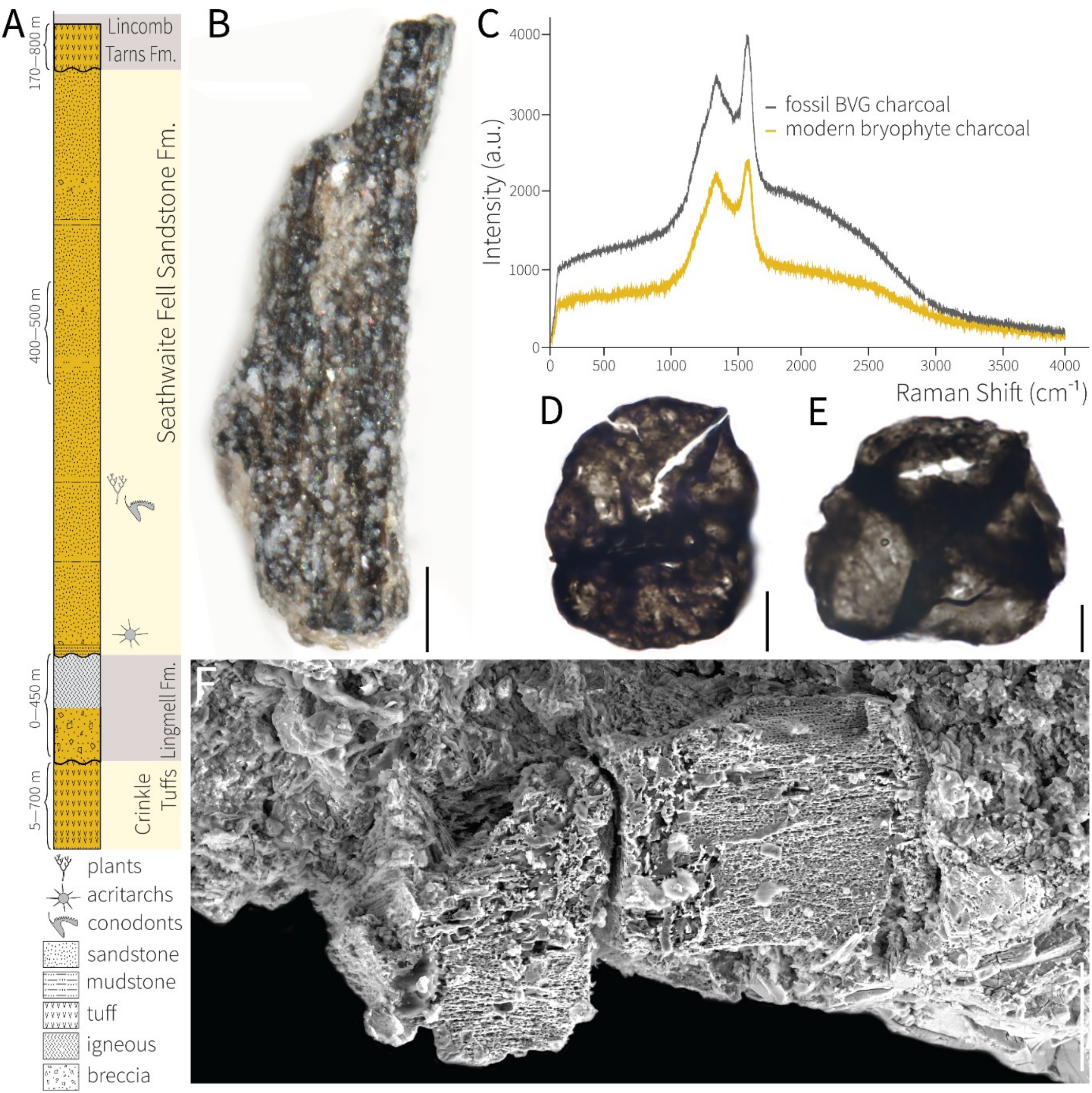
Geological context of Ordovician Borrowdale charcoal. (A) Schematic log through the Scafell Caldera succession in the Lake District, modified from Brown, Kokelaar, and Branney (2007). (B) Largest charcoal fragment extracted from the Seathwaite Fell Sandstone Formation, Borrowdale Volcanic Group. (C) Raman spectra of charcoal from the Seathwaite Fell Sandstone, compared to modern experimentally produced charcoal generated by charring moss. (D–E) Upper Ordovician cryptospore-like palynomorphs from the Eycott Volcanic Group in the Lake District, collected by Millward and Molyneux (1992). (F) *In situ* fractured charcoal showing cellular structure visible on a bedding plane, BVG. Scale bars: 10 µm (D, E), 50 µm (B, F).

## ORDOVICIAN CHARCOAL

Rare sub-millimetre fossils (methods in the Supplemental Material) were recovered by gentle hydrofluoric acid maceration of blue-green cleaved tuffaceous mudstones from Ruddy Gill (Fig. 1A; Figs S1A and S1B). The fossils are characterised by their three-dimensionality, black colour, silky lustre and high optical reflectance (Fig. 1B), brittle fracture, cell-wall homogenization (e.g., Figs 2A–2F and 3A), occasional tissue shrinkage, and a carbonaceous composition indicated by Raman spectroscopy (Fig. 1C) and energy-dispersive X-ray spectroscopy (EDS) elemental mapping (Figs S1E–S1F). These non-mineralized fragments are only slightly compressed, retaining three-dimensional form and fine cellular detail (Figs 2A–2F and 3A). Together, these characteristics are diagnostic of charcoalification (Scott, 2010).

**FIG. 2.**
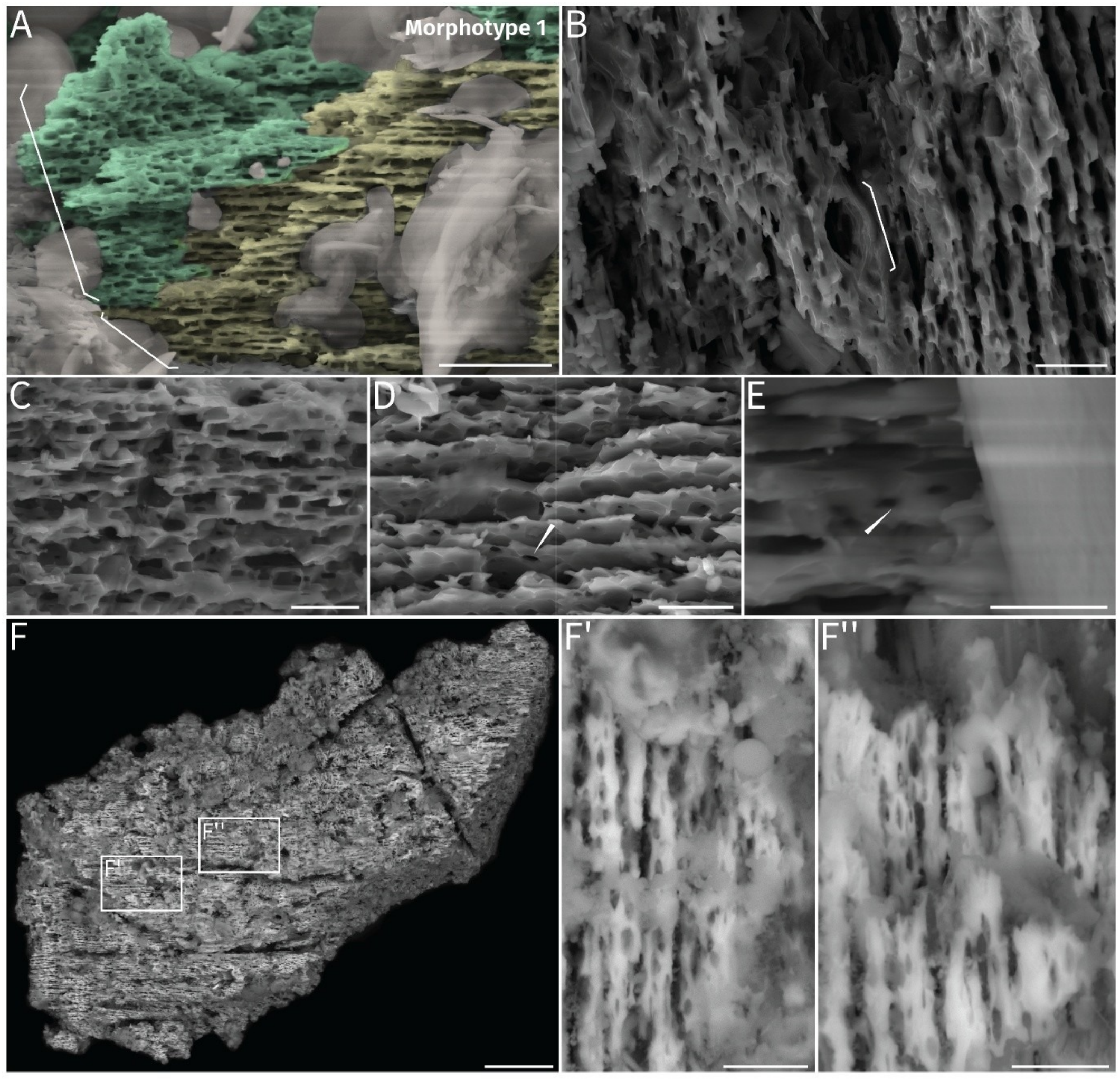
Morphotype 1, enigmatic charcoalified fossil from the Upper Ordovician Borrowdale Volcanic Group. (A) Fragmented axes of Morphotype 1 (SWF-I-3), with false colour highlighting differentiation between box-like cells (green) and elongate cells (yellow). (B) Transversely oriented cell, -SWF1-1-01. (C) Detail of box-like cells of Morphotype 1 (SWF-1-04). (D) Elongate cells of Morphotype 1 (SWF-2-01), with arrows highlighting pits. (E) Detail of finely micropitted elongate cells of Morphotype 1 (SWF-1-04), with arrows highlighting pits. (F) Fragmented axis SWF-6-04, highlighting elongate cells imaged with backscatter imaging (F’, F”). Scale bars: 20 µm (A, F), 2 µm (B–E, F’, F”).

Charcoal is produced by thermal volatilisation of terrigenous organic matter under oxygen-starved conditions (charring), which converts tissue into almost pure carbon, rendering it chemically inert while retaining fine anatomy that hinders further decomposition (Scott, 2010). As a result, charcoal has a high preservation potential and is encountered in terrestrial sediments and, with decreasing frequency away from land, in shallow marine sediments (Nichols and Jones, 1992).

Of the 129 recovered fragments in total, we interpret as charcoal only those that preserve primary cellular anatomy, which freshly fractured specimens reveal in exquisite three-dimensional detail. These comprise 65 specimens: 64 of Morphotype 1, described below, and a single tubular fossil, Morphotype 2, described below (Fig. 3). This criterion matters because there is a marked contrast between charcoal, in which the primary cellular structure of the charred tissue is preserved, and other thermally altered material that is amorphous, lacks cellular structure, and its origin is unidentifiable (Fig. S7). Contamination is ruled out by the presence of *in situ* charcoalified fragments attached to undigested rock matrix (e.g., Figs 1F and S6A).

**FIG. 3.**
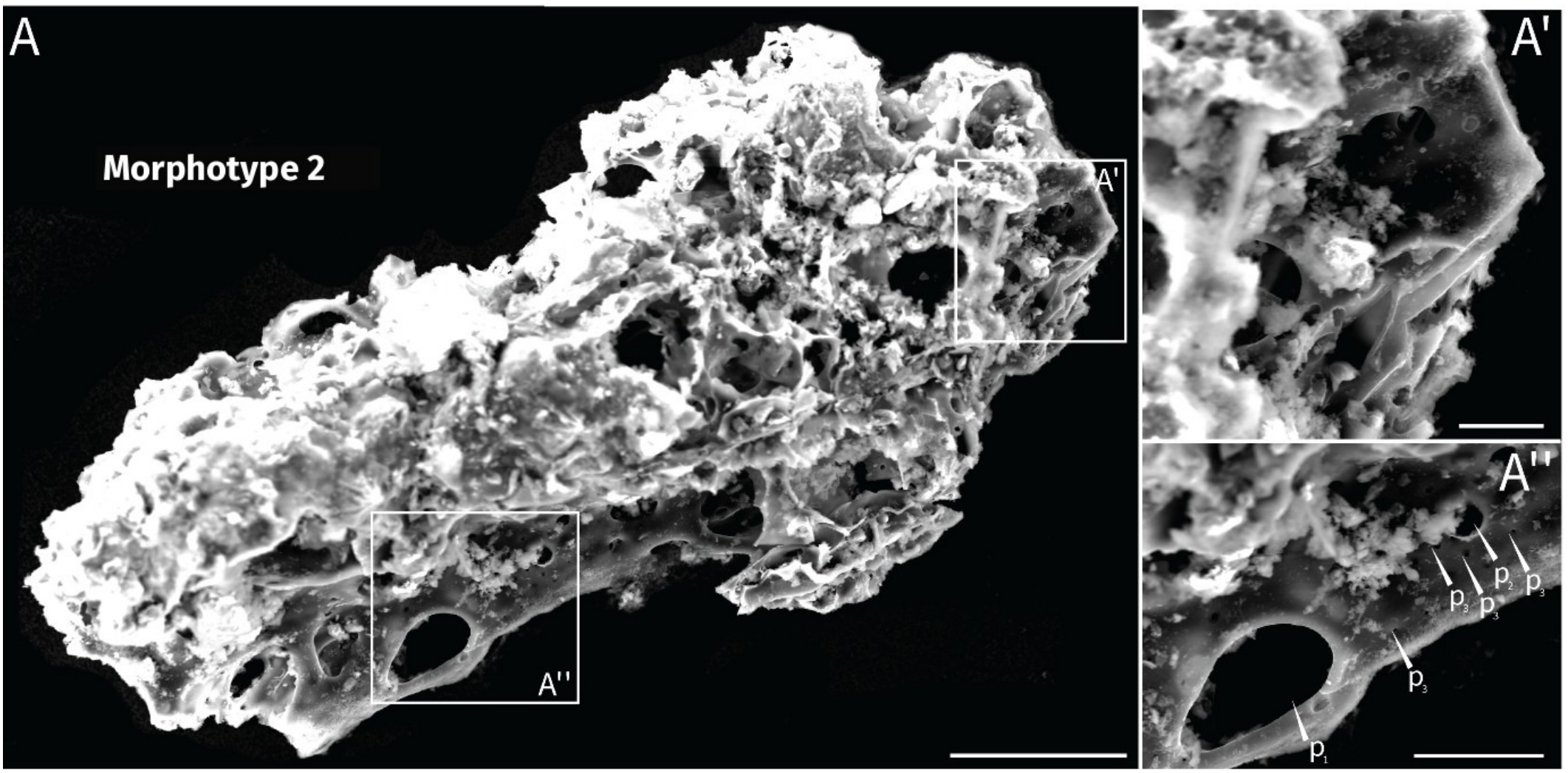
Morphotype 2, a charcoalified tubular fossil from the Upper Ordovician Borrowdale Volcanic Group. (A) Habitus view (SWF-I-6), with details of scattered pits and pitlets (A^′^, A^′′^). Scale bars: 50 µm (A), 20 µm (A^′′^), 5 µm (A^′^).

## SYSTEMATIC PALEONTOLOGY

### Incertae sedis

#### Morphotype 1

Figs 1B and 2A–2F; Figs S2–S5

##### Description

Axes with differentiated internal organisation comprising an outer zone of short, box-like cells and a coherent strand of markedly elongate cells, which may be central. Box-like cells 1.6–1.7 µm across, aspect ratio 2.1–3.4, walls approximately as thick as the lumen. Elongate cells at least ~20–50 µm long and 0.7–2.2 µm in maximum preserved diameter, bearing two size classes of wall perforation: irregular subcircular openings 0.75–0.9 µm across, and pores c. 0.2 µm across penetrating the wall at irregular intervals. Longitudinally oriented cells occasionally interrupted by single transversely oriented cells.

##### Systematic notes

Axes with an internally differentiated organisation, a central strand of aligned elongate cells enclosed by a zone of shorter, unspecialised cells, occur in several unrelated groups of Palaeozoic and modern organisms, and the organisation alone is not diagnostic of affinity. Brown algae are unlikely candidates; kelp trumpet hyphae are flexible, branched, swell into trumpet profiles and are much wider (Knoblauch *et al*., 2016). Fungal cords consist of interwoven, branching, transversely septate hyphae (Smith, 2016), whereas Morphotype 1 has unbranched, box-like cells packed wall-to-wall in regular files. Multicellular prokaryotes of similar cell width, such as thin filamentous cyanobacteria (trichomes ~0.5–3.5 µm wide) (Komárek and Anagnostidis, 2005) form simple uniseriate filaments, far less complex than the differentiated tissues of Morphotype 1.

Nematothalloids and nematophytes, tubular phytoclasts with stratified tissues, are heterogeneous: *Nematothallus* forms non-axial thalli of unbranched tubes (Lang, 1937; Edwards, 1982), whereas *Prototaxites* forms axes of interwoven, partly branched tubes ~5–50 µm wide, with medullary spots (Hueber, 2001; Honegger *et al*., 2018). Morphotype 1 differs in its narrower, unbranched elongate cells packed wall-to-wall in a coherent strand enclosed by box-like cells.

Specialised conductive tissue composed of elongate cells surrounded by parenchyma is found in many non-vascular plants clades (bryophytes) and all vascular plants (tracheophytes) (Kenrick and Crane, 1997). Like plant conducting strands, the elongate cells of Morphotype 1 are longitudinal, unbranched, packed wall-to-wall in a compact strand, surrounded by unspecialised cells and obliquely terminated, but they lack lignified secondary thickenings. Despite these similarities, Morphotype 1 differs from all aforementioned plant groups by its small cell diameter (0.7–2.2 µm), which is below the lower range of tracheid sizes reported in diminutive Silurian *Cooksonia* fragments (5–11 µm) (Edwards, Davies, and Axe, 1992).

We therefore cannot exclude that Morphotype 1 belongs to an unknown extinct lineage, as recently proposed for *Prototaxites* (Loron *et al*., 2026).

#### Morphotype 2

Fig. 3; Figs S1E and S6A–S6E

##### Material

A single, unusual charcoalified fragment (SWF-I-6).

##### Description

Elongate, homogenised fragment, approximately 344 × 111 µm, consisting of a set of tubes, connected by unbordered, large sub-elliptical openings (~16–29 µm in diameter), medium-sized circular openings (~4–6 µm in diameter) and minute pitlets (*<*1 µm). Tubes with a smooth but even surface, largely obscured by undigested mineral matrix.

## A NEW WINDOW ON EARLY PALEOZOIC LIFE ON LAND

The record of charcoal previously ended abruptly in the mid-Silurian (Glasspool and Gastaldo, 2023). Because charcoal is often wildfire-derived (Scott, 2010), its absence from older strata has been linked to low atmospheric oxygen levels (*<*15%), which would not sustain combustion (Belcher and McElwain, 2008), and conceivably due to the presumed absence of vegetation on land. Against this backdrop, charcoal in the Upper Ordovician is unexpected.

The restriction of charcoal to the tuffaceous facies of the volcaniclastic Seathwaite Fell Sandstone, and its absence from non-tuffaceous sediments and extrusive rocks (Fig. 1A), point to a volcanogenic origin: modern eruptions show that hot ash and pyroclastic flows can entomb vegetation, producing charcoal through smouldering (Scott, 2010). These unusual taphonomic conditions—entombment in volcanic ash followed by aqueous transport—explain the exceptional preservation of the Borrowdale charcoal and why Ordovician terrestrial organisms have remained elusive, and offer a new target for locating early terrestrial biotas. Although charcoal is typically used as a proxy for wildfire activity and thus for minimum atmospheric oxygen concentrations (Belcher and McElwain, 2008), the volcanogenic origin of our material means no such inference can be drawn here.

Whatever its affinity, Morphotype 1 shows that organisms with differentiated tissues lived on Ordovician land surfaces. This is congruent with the idea that pre-Silurian terrestrial ecosystems were likely colonised by cryptogamic ground covers (CGCs)—communities of diminutive bryophyte-grade plants, lichens, algae and bacteria (Mitchell *et al*., 2021). The Borrowdale charcoal thus offers a direct glimpse of the kinds of organisms such ground covers may have contained.

## ORDOVICIAN CRYPTOGAMIC GROUND COVERS

Our findings bear on the long-standing proposal that Ordovician CGCs exerted a first-order influence on global biogeochemical cycles. Non-vascular vegetation enhances silicate weathering in modern experiments, and scaled globally this could drive substantial CO_2_ drawdown; box models incorporating enhanced silicate and phosphorus weathering by non-vascular vegetation reproduce the approximate magnitude of Ordovician cooling (Lenton *et al*., 2012) and spatially explicit, process-based simulations independently support a high weathering and climate potential for such vegetation at this time (Porada *et al*., 2014). These models have so far been parameterised from modern analogues. Our findings add physical evidence of Late Ordovician terrestrial organisms and, in doing so, supply an independent observational constraint. Morphotype 1 shows that Late Ordovician land surfaces hosted organisms with differentiated tissues, including perforated elongate cells that may have served in internal fluid conduction. Naturally, plant-driven weathering is not the only explanation on offer for Ordovician cooling: enhanced weathering of tropical mafic terranes following the Taconic orogeny (Swanson-Hysell and Macdonald, 2017) and elevated volcanic nutrient supply (Longman *et al*., 2021) have both been proposed, and are not mutually exclusive with a biotic contribution.

## DATA AVAILABILITY

Figured specimens are housed in the Sedgwick Museum of Earth Sciences, Cambridge, UK. Additional photomicrographs are provided in the Supplemental Material.

Raw data (zircon U–Pb analyses, Raman spectra, XCT volumes, accompanying code) are available from Zenodo (doi:10.5281/zenodo.23891714)

## ACKNOWLEDGMENTS

E.T. thanks Nick Butterfield for laboratory access and critical comments during early stages of research; Stewart G. Molyneux for early advice on Lake District geology; Iris Buisman and Rosa Danisi for kind and patient training and help with electron microscopy and X-ray spectroscopy. E.T. is supported by the Harding Postgraduate Scholars Programme and the C-CLEAR NERC DTP scholarship, University of Cambridge. Fieldwork was conducted with approval from the National Trust. Microtomography was supported by the NXCT Access Scheme no. 1057 (EP/T02593X/1), and synchrotron work by Diamond Standard Access grants MG39978 and MG40269. During preparation of this work, E.T. used Claude (Anthropic) to merge co-author revisions, reformat the manuscript and check grammar; the authors take full responsibility for the content.

## References

Belcher, C. M.and McElwain, J. C., “Limits for combustion in low O2 redefine paleoatmospheric predictions for the Mesozoic,” Science 321, 1197–1200 (2008).

Branney, M. J., “The subaerial setting of the Ordovician Borrowdale Volcanic Group, English Lake District,” Journal of the Geological Society 145, 887–890 (1988).

Brown, R. J., Kokelaar, B. P., and Branney, M. J., “Widespread transport of pyroclastic density currents from a large silicic tuff ring: the Glaramara tuff, Scafell caldera, English Lake District, UK,” Sedimentology 54, 1163–1190 (2007).

Edwards, D., “Fragmentary non-vascular plant microfossils from the late Silurian of Wales,” Botanical Journal of the Linnean Society 84, 223–256 (1982).

Edwards, D., Davies, K. L., and Axe, L., “A vascular conducting strand in the early land plant Cooksonia,” Nature 357, 683–685 (1992).

Glasspool, I., Edwards, D., and Axe, L., “Charcoal in the Silurian as evidence for the earliest wildfire,” Geology 32, 381–383 (2004).

Glasspool, I. J.and Gastaldo, R. A., “A baptism by fire: fossil charcoal from eastern Euramerica reveals the earliest (Homerian) terrestrial biota evolved in a flammable world,” Journal of the Geological Society 180, jgs2022–072 (2023).

Honegger, R., Edwards, D., Axe, L., and Strullu-Derrien, C., “Fertile Prototaxites taiti: a basal ascomycete with inoperculate, polysporous asci lacking croziers,” Philosophical Transactions of the Royal Society B: Biological Sciences 373, 20170146 (2018).

Hueber, F. M., “Rotted wood–alga–fungus: the history and life of Prototaxites Dawson 1859,” Review of Palaeobotany and Palynology 116, 123–158 (2001).

Kenrick, P.and Crane, P. R., The Origin and Early Diversification of Land Plants: A Cladistic Study (Smithsonian Institution Press, Washington, 1997).

Kneeler, B. C.and McConnell, B. J., The Seathwaite Fell Formation in the Central Fells. British Geological Survey Technical Report WA/93/43 (British Geological Survey, Keyworth, 1993).

Knoblauch, J., Tepler Drobnitch, S., Peters, W. S., and Knoblauch, M., “In situ microscopy reveals reversible cell wall swelling in kelp sieve tubes: one mechanism for turgor generation and flow control?” Plant, Cell & Environment 39, 1727–1736 (2016).

Komárek, J.and Anagnostidis, K., Süßwasserflora von Mitteleuropa. Cyanoprokaryota. Oscillatoriales (Elsevier Spektrum Akademischer Verlag, 2005).

Lang, W. H., “IV - On the plant-remains from the Downtonian of England and Wales,” Philosophical Transactions of the Royal Society of London. B, Biological Sciences 227, 245–291 (1937).

Lenton, T. M., Crouch, M., Johnson, M., Pires, N., and Dolan, L., “First plants cooled the Ordovician,” Nature Geoscience 5, 86–89 (2012).

Libertín, M., Kvaček, J., Bek, J., Žárský, V., and Štorch, P., “Sporophytes of polysporangiate land plants from the early Silurian period may have been photosynthetically autonomous,” Nature Plants 4, 269–271 (2018).

Longman, J., Mills, B. J. W., Manners, H. R., Gernon, T. M., and Palmer, M. R., “Late Ordovician climate change and extinctions driven by elevated volcanic nutrient supply,” Nature Geoscience 14, 924–929 (2021).

Loron, C. C., Cooper, L. M., McMahon, S., Jordan, S. F., Gromov, A. V., Humpage, M., Rodgers, N., Pichevin, L., Vondracek, H., Alexander, R., Rodriguez Dzul, E., Brasier, A. T., Krings, M., and Hetherington, A. J., “Prototaxites fossils are structurally and chemically distinct from extinct and extant Fungi,” Science Advances 12, eaec6277 (2026).

Lozano-Fernandez, J., Carton, R., Tanner, A. R., Puttick, M. N., Blaxter, M., Vinther, J., Olesen, J., Giribet, G., Edgecombe, G. D., and Pisani, D., “A molecular palaeobiological exploration of arthropod terrestrialization,” Philosophical Transactions of the Royal Society B 371, 20150133 (2016).

Millward, D.and Evans, J., “U–Pb chronology and duration of late Ordovician magmatism in the English Lake District,” Journal of the Geological Society 160, 773–781 (2003).

Millward, D., Johnson, E. W., Beddoe-Stephens, B., Young, B., Kneeler, B. C., Lee, M. K., and Fortey, N. J., Geology of the Ambleside District: Memoir for 1: 50 000 Geological Sheet 38 (England and Wales) (British Geological Survey, Keyworth, 2000).

Millward, D.and Molyneux, S. G., “Field and biostratigraphic evidence for an unconformity at the base of the Eycott Volcanic Group in the English Lake District,” Geological Magazine 129, 77–92 (1992).

Mitchell, R. L., Strullu-Derrien, C., Sykes, D., Pressel, S., Duckett, J. G., and Kenrick, P., “Cryptogamic ground covers as analogues for early terrestrial biospheres: Initiation and evolution of biologically mediated proto-soils,” Geobiology 19, 292–306 (2021).

Molyneux, S. G., Harper, D. A. T., Cooper, M. R., Philip Hollis, S., Raine, R. J., Rushton, A. W. A., Smith, M. P., Stone, P., Williams, M., Woodcock, N. H., and Zalasiewicz, J. A., “A synopsis of the Ordovician System in its birthplace – Britain and Ireland,” Geological Society, London, Special Publications 532, 191–266 (2023).

Morris, J. L., Puttick, M. N., Clark, J. W., Edwards, D., Kenrick, P., Pressel, S., Wellman, C. H., Yang, Z., Schneider, H., and Donoghue, P. C., “The timescale of early land plant evolution,” Proceedings of the National Academy of Sciences 115, E2274–E2283 (2018).

Nichols, G.and Jones, T., “Fusain in Carboniferous shallow marine sediments, Donegal, Ireland: the sedimentological effects of wildfire,” Sedimentology 39, 487–502 (1992).

Porada, P., Weber, B., Elbert, W., Pöschl, U., and Kleidon, A., “Estimating impacts of lichens and bryophytes on global biogeochemical cycles,” Global Biogeochemical Cycles 28, 71–85 (2014).

Salamon, M. A., Gerrienne, P., Steemans, P., Gorzelak, P., Filipiak, P., Le Hérissé, A., Paris, F., Cascales-Miñana, B., Brachaniec, T., Misz-Kennan, M., Nied źwiedzki, R., and Trela, W., “Putative Late Ordovician land plants,” New Phytologist 218, 1305–1309 (2018).

Scott, A. C., “Charcoal recognition, taphonomy and uses in palaeoenvironmental analysis,” Palaeogeography, Palaeoclimatology, Palaeoecology 291, 11–39 (2010).

Shillito, A. P.and Davies, N. S., “Death near the shoreline, not life on land: Ordovician arthropod trackways in the Borrowdale Volcanic Group, UK,” Geology 47, 55–58 (2019).

Smith, M. R., “Cord-forming Palaeozoic fungi in terrestrial assemblages,” Botanical Journal of the Linnean Society 180, 452–460 (2016).

Swanson-Hysell, N. L.and Macdonald, F. A., “Tropical weathering of the Taconic orogeny as a driver for Ordovician cooling,” Geology 45, 719–722 (2017).

Wellman, C. H., Osterloff, P. L., and Mohiuddin, U., “Fragments of the earliest land plants,” Nature 425, 282–285 (2003).

Wellman, C. H.and Strother, P. K., “The terrestrial biota prior to the origin of land plants (embryophytes): a review of the evidence,” Palaeontology 58, 601–627 (2015).

