## Supplemental Material 1 for "Volcanogenic charcoal sheds light on Ordovician life on land"

(Dated: 4 December 2026)

### S1. METHODS

#### *Locality*

Fossils were collected from a stream section along Ruddy Gill, approximately 750 m SSE of Stockley Bridge below the summit of Seathwaite Fell, Lake District, England (N54°28.5279′, W003°11.1263′; Fig. S1A, B). The section exposes finely laminated tuffaceous sandstone and siltstone (Fig. S1C) dipping 27° to the southeast and cleaved at 90° to bedding. Fieldwork was conducted with approval from the National Trust.

#### *Fossil preparation*

Mudstone samples were washed, cleaned with a metal brush and cut on a diamond saw to remove oxidised surfaces. Where necessary, rocks were treated in an ultrasonicator. Rocks were crushed on a small anvil before being placed in dilute hydrochloric and hydrofluoric acids, then gently rinsed through a 60 µm screen fitted into a collapsible sieve. Care was taken to ensure all laboratory materials and surfaces that came into contact with the material were either new (e.g., beakers, sieves, Petri dishes etc.) or, when this was not feasible (e.g., hammer), cleaned in ethanol and ultrasonicated before use. Water-suspended residues were examined under a stereomicroscope, and fossils were hand-picked using an eyelash brush and a fine pipette. Recognition and manual collection of fossils is complicated by their very low abundance and opaque appearance, which makes diminutive fragments difficult to distinguish from opaque minerals. Figured specimens are housed in the Sedgwick Museum of Earth Sciences, Cambridge, UK (CAMSM).

#### *Imaging and microanalysis*

Macrophotography was performed using a Sony $\alpha$7 IV with Laowa Aurogon 35× and 50× apochromatic lenses on a motorised rail. Reflected- and transmitted-light microscopy used a Sony $\alpha$7 IV mounted on Zeiss Jenatech, Jenamed and Jenalab Pol microscopes. Scanning electron microscopy and Energy Dispersive X-ray Spectroscopy (EDS) of uncoated specimens on aluminium stubs were conducted with an FEI Quanta 650 FEG.

Raman spectroscopy measurements were made using a Renishaw Ramascope spectrometer model 2000. The system was equipped with an Ar+ laser as an excitation source operating at a wavelength of 514 nm and maximum laser power of 20 mW. The analyses were performed by focusing the laser with an objective lens magnification x50 onto the specimen surface through an Leica DMLM optical microscope, giving a laser spot diameter of $\sim$2 µm. The incident beam diameter was recorded using a digital camera. The laser power at the specimen surface was of the order 5 mW and an acquisition time of 30 s was used for each spectrum over the wavenumber range 100–4000 $cm^{-1}$. Prior to analysis, the spectrometer was calibrated using a monocrystalline silicon standard specimen. Peak fitting and deconvolution of Raman spectra were performed using GRAMS32 software.

For transmission X-ray microscopy, selected charcoal samples were mounted onto insect pins (Entosphinx, size 000) with epoxy resin. X-ray computed microtomography (XCT) was performed at the Centre for Imaging, Metrology, and Additive Technologies (CiMAT), University of Warwick, using a Zeiss Versa 620 system. Scans used 60 kV beam energy, 108 µA beam current, a 2000 × 2000 pixel detector, and 12 s exposure per projection, with 3201 projections acquired. No filtration or frame averaging was applied. Reconstructions used a standard FDK algorithm (Feldkamp, Davis, and Kress, 1984) with no beam-hardening correction.

#### *Geochronology*

Zircons (Figure S1D) were extracted from the samples at Wuhan SampleSolution Analytical Technology Co., Ltd. (Wuhan, China). Dried rock samples were broken down with a jaw crusher and then a roller mill. The crushed material was sieved repeatedly to $<$180 µm. A heavy-mineral fraction was concentrated by hand panning. Once dry, it was cleaned with a hand magnet and then an electromagnetic separator, and the non-magnetic residue was separated in heavy liquid. The resulting zircon concentrate was briefly heated in concentrated nitric acid (5–10 min) to remove adhering impurities. Individual zircon grains were then hand-picked under a stereomicroscope.

U–Pb isotopes and trace elements were measured at the same time on single zircon grains by laser ablation inductively coupled plasma mass spectrometry (LA-ICP-MS) at the same laboratory. The setup was a GeolasPro 193 nm ArF excimer laser ablation system coupled to an Agilent 7900 quadrupole ICP-MS. Helium carried the ablated material, and argon was mixed in before the plasma to tune sensitivity. Analyses used a 32 µm spot at 5 Hz. Each one consisted of about 20–30 s of gas-blank measurement followed by 50 s of ablation. Zircon 91500 (Wiedenbeck *et al.*, 1995) was the primary standard for U–Pb isotopic fractionation, and NIST SRM 610 glass was the calibration standard for trace elements. Data were reduced offline in ICPMSDataCal (Liu *et al.*, 2010), which covered signal and blank selection, drift correction and calculation of isotope ratios, ages and element concentrations. Concordia diagrams and analyses were performed in R (Ludwig and Mundil, 2002; Sircombe, 2004; Vermeesch, 2012).

#### *Age calculation*

Detrital zircon U–Pb ages are reported with $2\sigma$ uncertainties; the maximum depositional age of the fossiliferous horizon is based on the youngest zircon grain (Figure S1H).

### S2. SYSTEMATIC PALAEONTOLOGY

#### *Morphotype 1*

Figs. 1B and 2A–2F; Figs. S2–S5

**Reference specimen.** Single charcoal fragment (Fig. 1B) permanently mounted for tomography (SWF-1t), deposited in CAMSM [add accession ID]

**Material.** Known from 63 fragments of charcoalified axes, mounted on SEM stubs and 1 fragment mounted in epoxy resin for microtomography. Deposited in the Sedgwick Museum of Earth Sciences, University of Cambridge (CAMSM), the Nanjing Institute of Geology and Palaeontology (NIGPAS).

**Locality and horizon.** Ruddy Gill, Seathwaite Fell, Lake District, England. Sandbian–early Katian (Caradoc) Seathwaite Fell Sandstone Formation of the Borrowdale Volcanic Group.

#### *Amorphous particles not interpreted as charcoal*

Figure S7

**Material.** Five figured particles (SWF-1-11; SWF-2-01; SWF-5-05; SWF-7-06; SWF-9-04).

**Remarks.** The macerations also yielded black, opaque particles that lack primary cellular structure (Fig. S7): vesicular, glassy fragments; flat sheets with bubble-like blistering; and smooth-walled tubular fragments, one with a row of small circular pits. There is a marked contrast between charcoal, which preserves the primary cellular structure of the charred tissue (e.g. Figs 2, 3, S2–S6), and thermally altered material in which no such structure survives. Because these particles lack cellular anatomy, their origin cannot be determined.


Feldkamp, L. A., Davis, L. C., and Kress, J. W., “Practical cone-beam algorithm,” Journal of the Optical Society of America A **1**, 612–619 (1984).

Liu, Y., Gao, S., Hu, Z., Gao, C., Zong, K., and Wang, D., “Continental and oceanic crust recycling-induced melt-peridotite interactions in the Trans-North China Orogen: U-Pb dating, Hf isotopes and trace elements in zircons from mantle xenoliths,” Journal of Petrology **51**, 537–571 (2010).

Ludwig, K. R.and Mundil, R., “Extracting reliable U-Pb ages and errors from complex populations of zircons from Phanerozoic tuffs,” Geochimica et Cosmochimica Acta **66**, A461 (2002).

Millward, D., Johnson, E. W., Beddoe-Stephens, B., Young, B., Kneeler, B. C., Lee, M. K., and Fortey, N. J., *Geology of the Ambleside District: Memoir for 1: 50 000 Geological Sheet 38 (England and Wales)* (British Geological Survey, Keyworth, 2000).

Millward, D.and Molyneux, S. G., “Field and biostratigraphic evidence for an unconformity at the base of the Eycott Volcanic Group in the English Lake District,” Geological Magazine **129**, 77–92 (1992).

Sircombe, K. N., “AgeDisplay: an EXCEL workbook to evaluate and display univariate geochronological data using binned frequency histograms and probability density distributions,” Computers & Geosciences **30**, 21–31 (2004).

Vermeesch, P., “On the visualisation of detrital age distributions,” Chemical Geology **312-313**, 190–194 (2012).

Wiedenbeck, M., Allé, P., Corfu, F., Griffin, W., Meier, M., Oberli, F., Quadt, A. V., Roddick, J., and Spiegel, W., “Three natural zircon standards for U-Th-Pb, Lu-Hf, trace element and REE analyses,” Geostandards Newsletter **19**, 1–23 (1995).

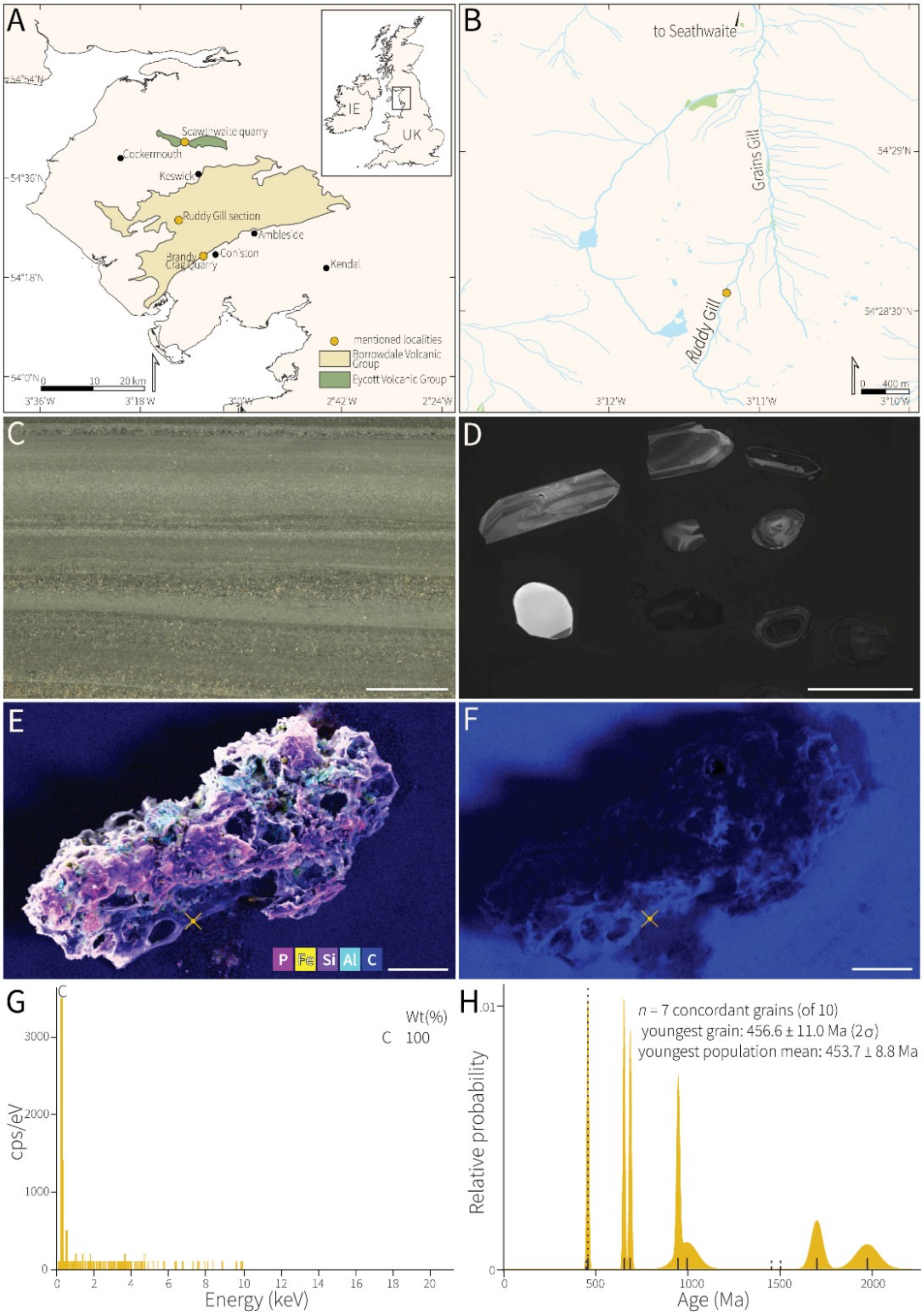


FIG. S1. **Geological context of Ordovician Borrowdale charcoal.** (A) Schematic map of the Lake District, highlighting palynologically significant localities reported here and in the literature (Millward and Molyneux, 1992; Millward *et al.*, 2000) within the roughly contemporaneous Late Ordovician Borrowdale and Eycott Volcanic Groups. (B) Field map of the Seathwaite Fell Sandstone Formation, outcrop along Ruddy Gill. (C) Fossiliferous, finely bedded blue-green siltstones from Borrowdale. (D) Cathodoluminescence images of detrital zircon from the fossiliferous horizon. (E) Energy Dispersive X-ray Spectroscopy (EDS) elemental map of a charcoal fragment with undigested mineral matrix. (F) Elemental map of carbon for the above. (G) EDS point spectrum of the charcoal fragment. (H) Detrital zircon KDE age spectra for the fossiliferous horizon of the Seathwaite Fell Sandstone Formation, providing a maximum Upper Ordovician age (youngest grain: 456.6 ± 11.0 Ma, $2\sigma$) for the biota. Scale bar: 1 cm (C), 100 μm (D), 50 μm (E, F).

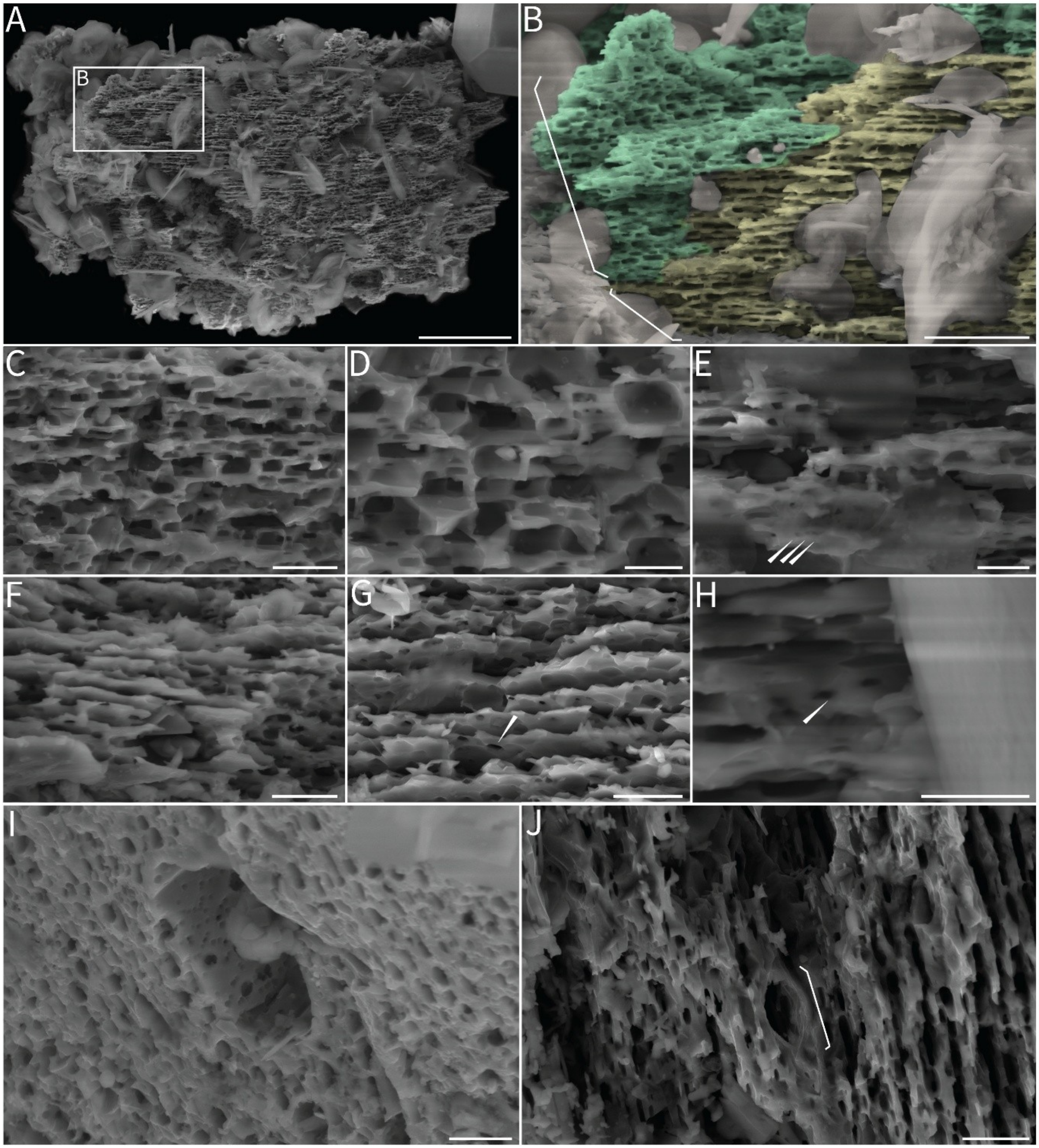


FIG. S2. **Morphotype 1 from the Upper Ordovician Borrowdale Volcanic Group.** (A) Fragmented axes, SWF-I-3. (B) Detail of axis SWF-1-03, with false colour highlighting differentiation between box-like cells (green) and elongate cells (yellow). (C–D) Detail of box-like cells, SWF-1-04. (E) Elongate cell, with arrows highlighting micropores, SWF-1-04. (F–H) Elongate cells, with arrows highlighting pits. (F) SWF-1-06. (G) SWF-2-01. (H) SWF-1-04. (I) Box-like cells, showing cell wall pitting, SWF-1-07. (J) Transversely oriented cell, -SWF1-1-01. Scale bars: 20 µm (A), 5 µm (B), 2 µm (C, F, G, I, J), 1 µm (D, E, H).

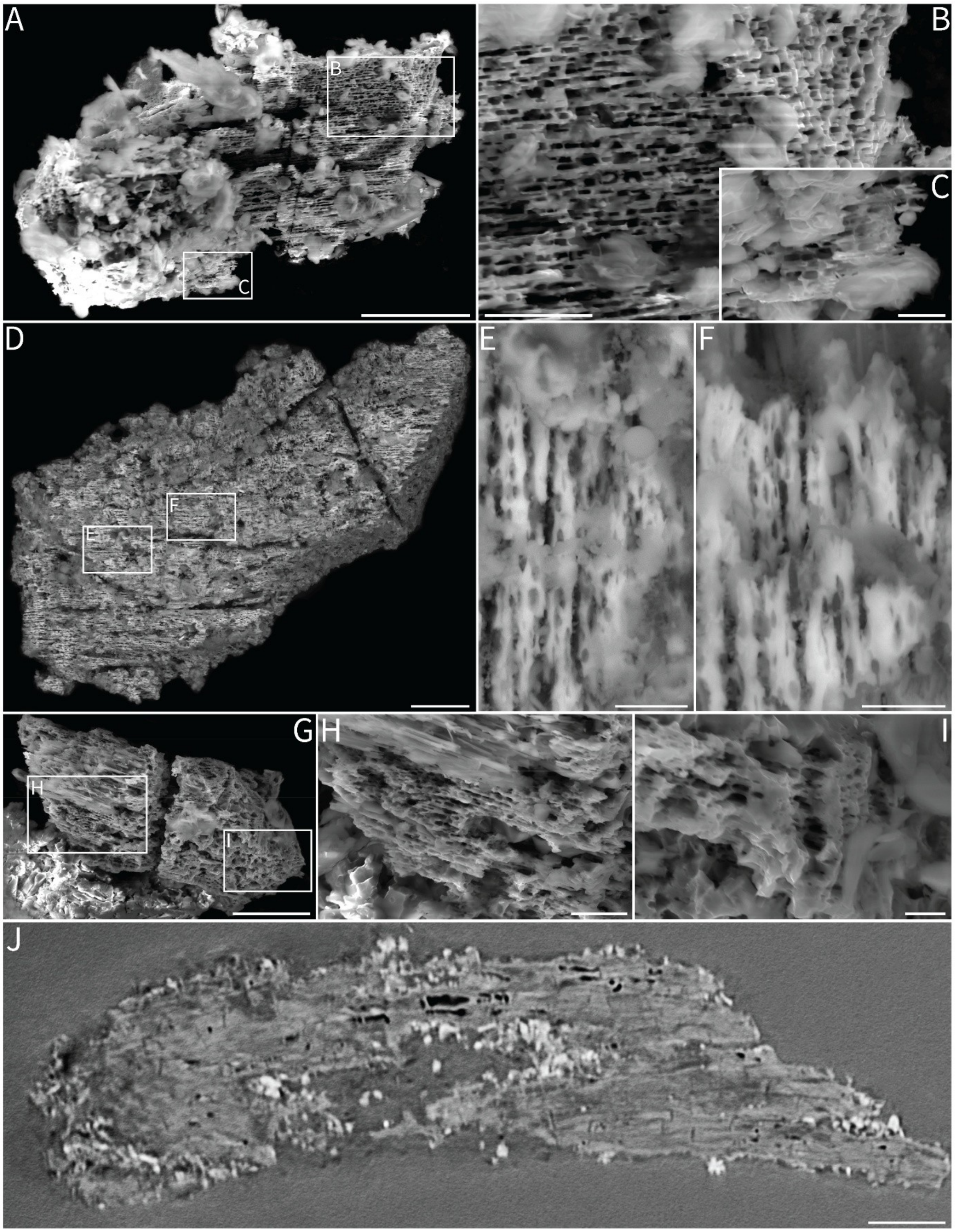


FIG. S3. **Morphotype 1 from the Upper Ordovician Borrowdale Volcanic Group.** (A) Fragmented axis SWF-2-03, highlighting box-like cells (B, C). (D) Fragmented axis SWF-6-04, highlighting elongate cells imaged with backscatter imaging (E, F). (G) Fragmented axis SWF-2-04 with extensive mineral matrix, highlighting box-like cells (H) with cell wall perforations (I). (J), Tomographic section through an uncommonly large charcoalified axis, SWF-1t. Scale bars: 20 µm (A, D, G, J), 5 µm (B, H), 2 µm (C, E, F, I).

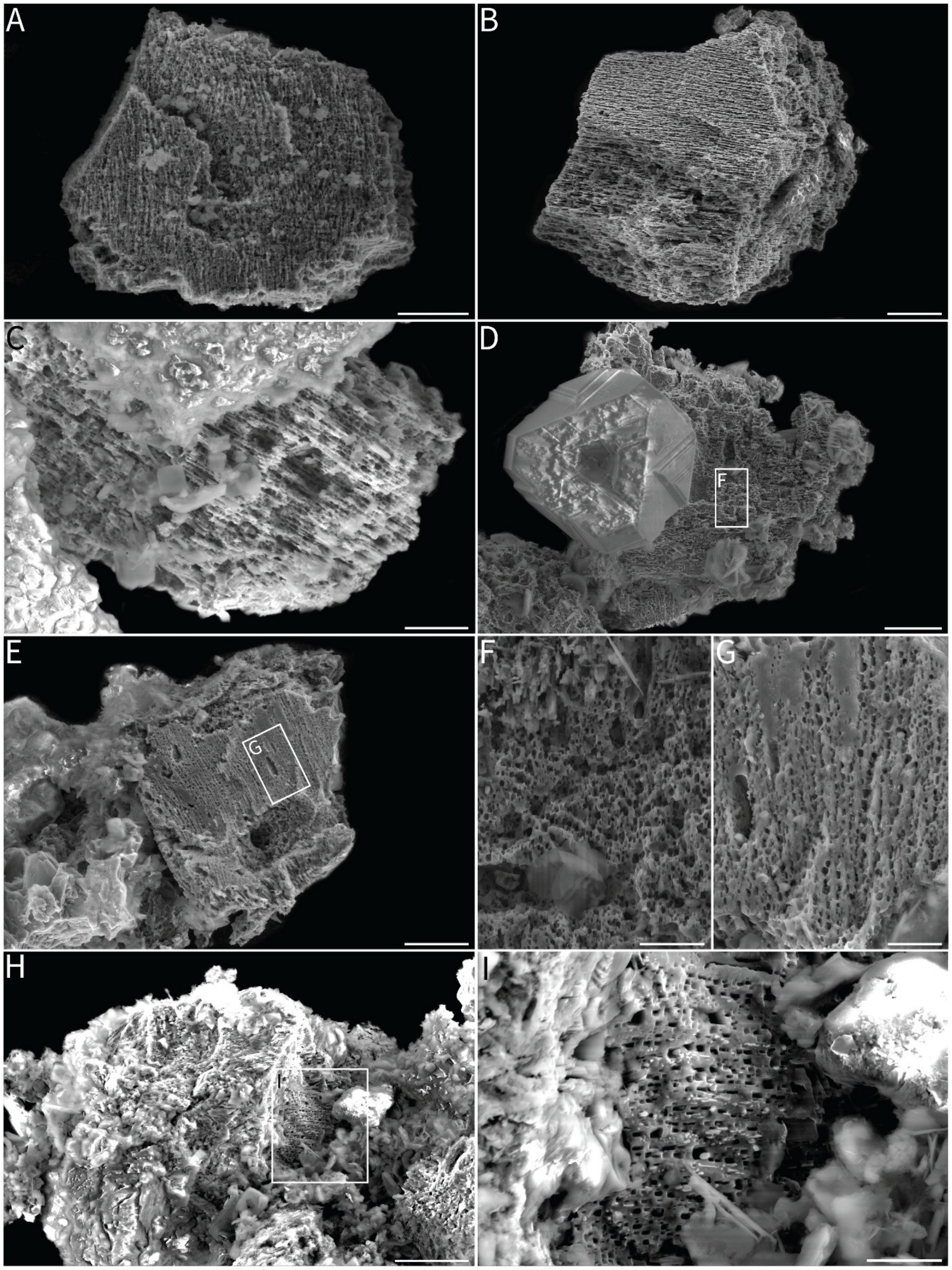


FIG. S4. **Charcoalified axes from the Upper Ordovician of Borrowdale, cf. Morphotype 1.** (A) Axis SWF-5-03. (B) Axis SWF-2-01. (C) SWF-2-04. (D) Axis SWF-1-03 with detail of box-like cells (F). (E) Axis SWF-4-12 with detail of box-like cells (G). (H) SWF-2-04 with detail of cells (I). Scale bars: 20 µm (A, B, D, E, H), 10 µm (B), 5 µm (F, G, I).

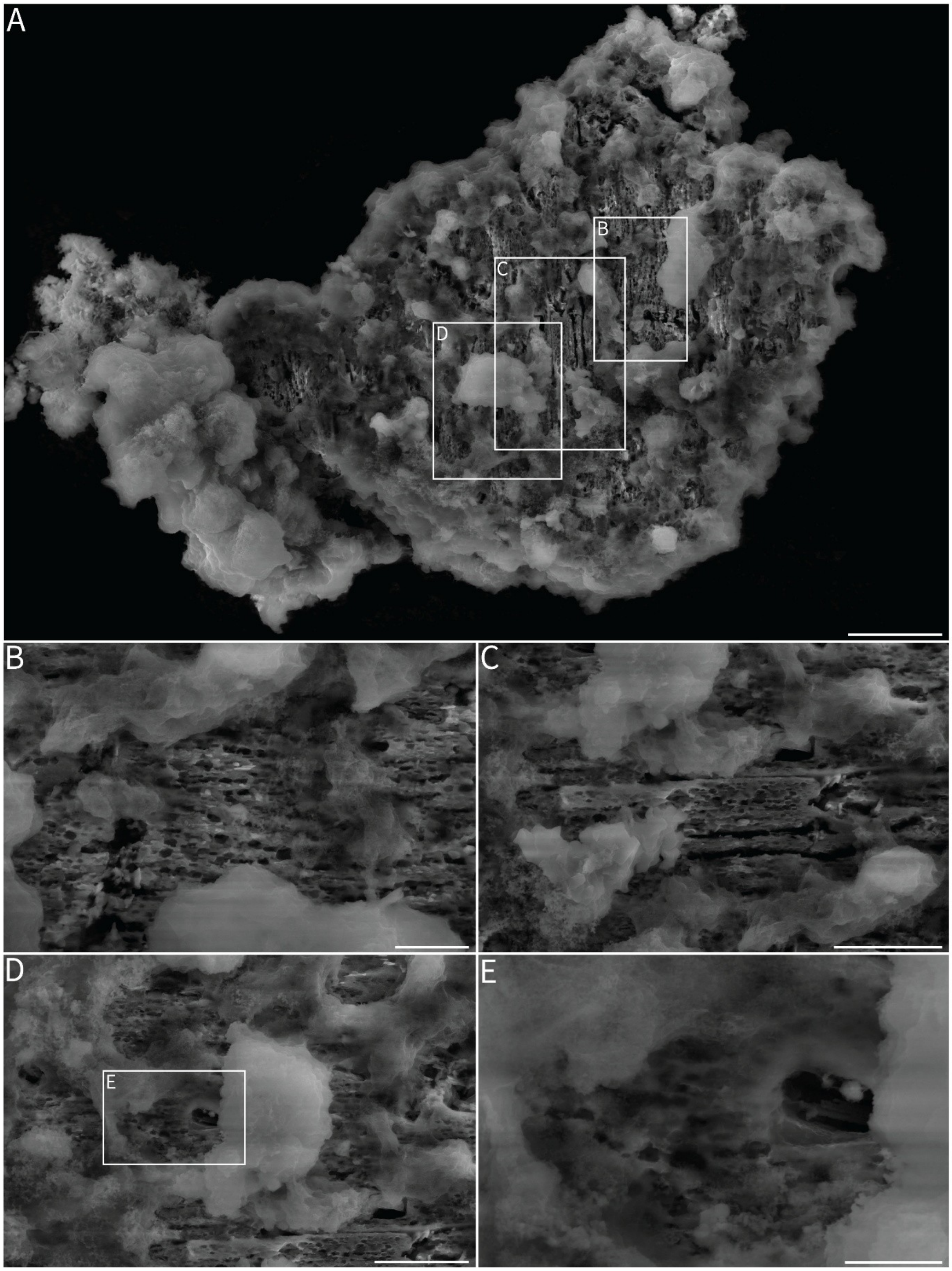


FIG. S5. **Charcoalified axis from the Upper Ordovician Borrowdale Volcanic Group, cf. Morphotype 1 (SWF-5-04).** (A) habitus view of charcoalified fragment. (B–D) Detail of box-like cells. (E) Detail of transversely oriented cell. Scale bars: 20 µm (A), 10 µm (C, D), 5 µm (B), 2 µm (E).

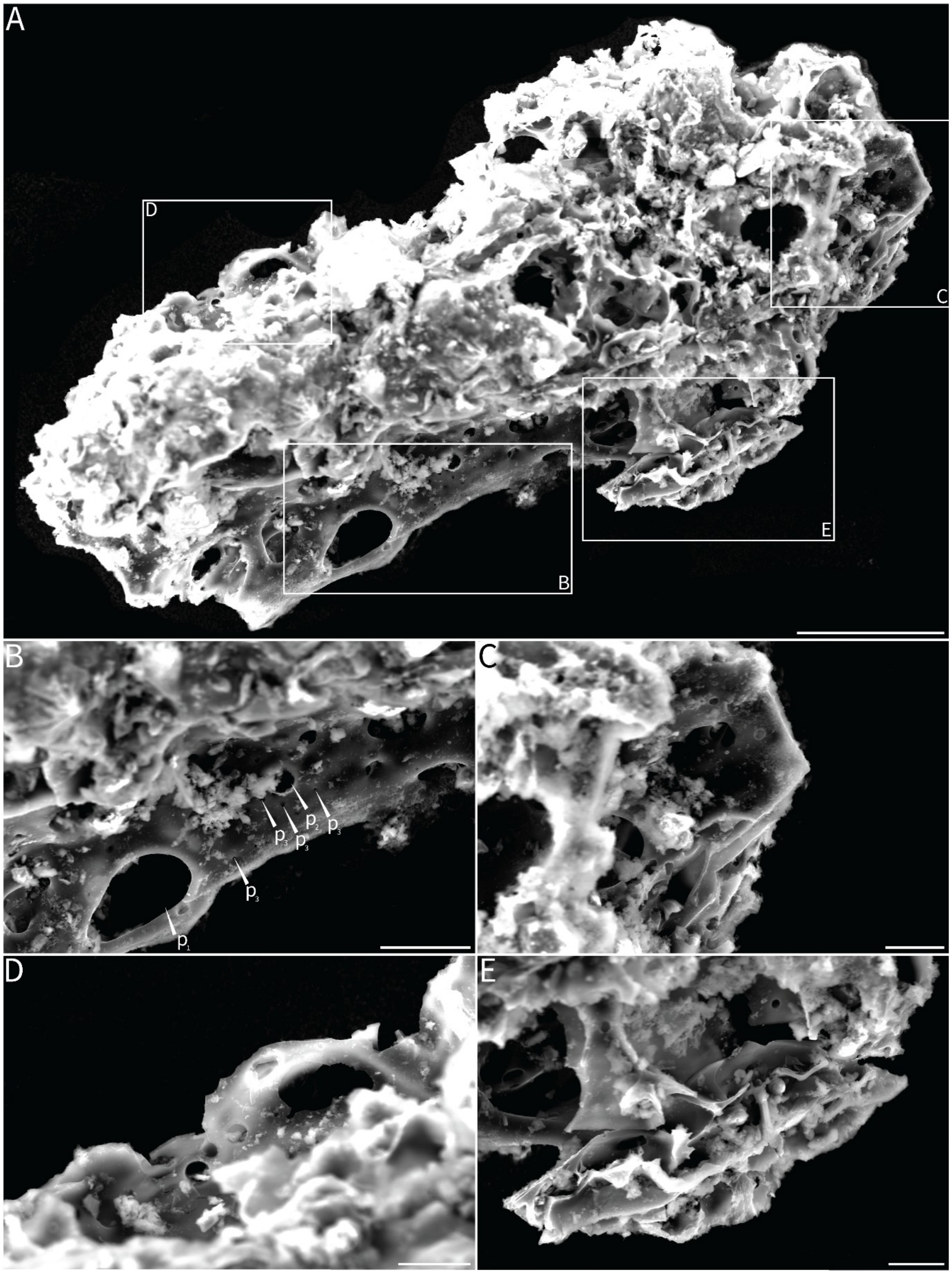


FIG. S6. **Morphotype 2, a charcoalified tubular fossil from the Upper Ordovician Borrowdale Volcanic Group.** (A) Habitus view, specimen SWF-I-6. (B) Detail of cell wall openings, highlighting large oval pits ($p_1$), circular pits ($p_2$) and minute pitlets ($p_3$). (C) Apex, showing tubular structure. (D) Pitted cell wall. (E) Broken fragment showing internal cell wall morphology. Scale bars: 50 µm (A), 20 µm (B), 10 µm (C–E).

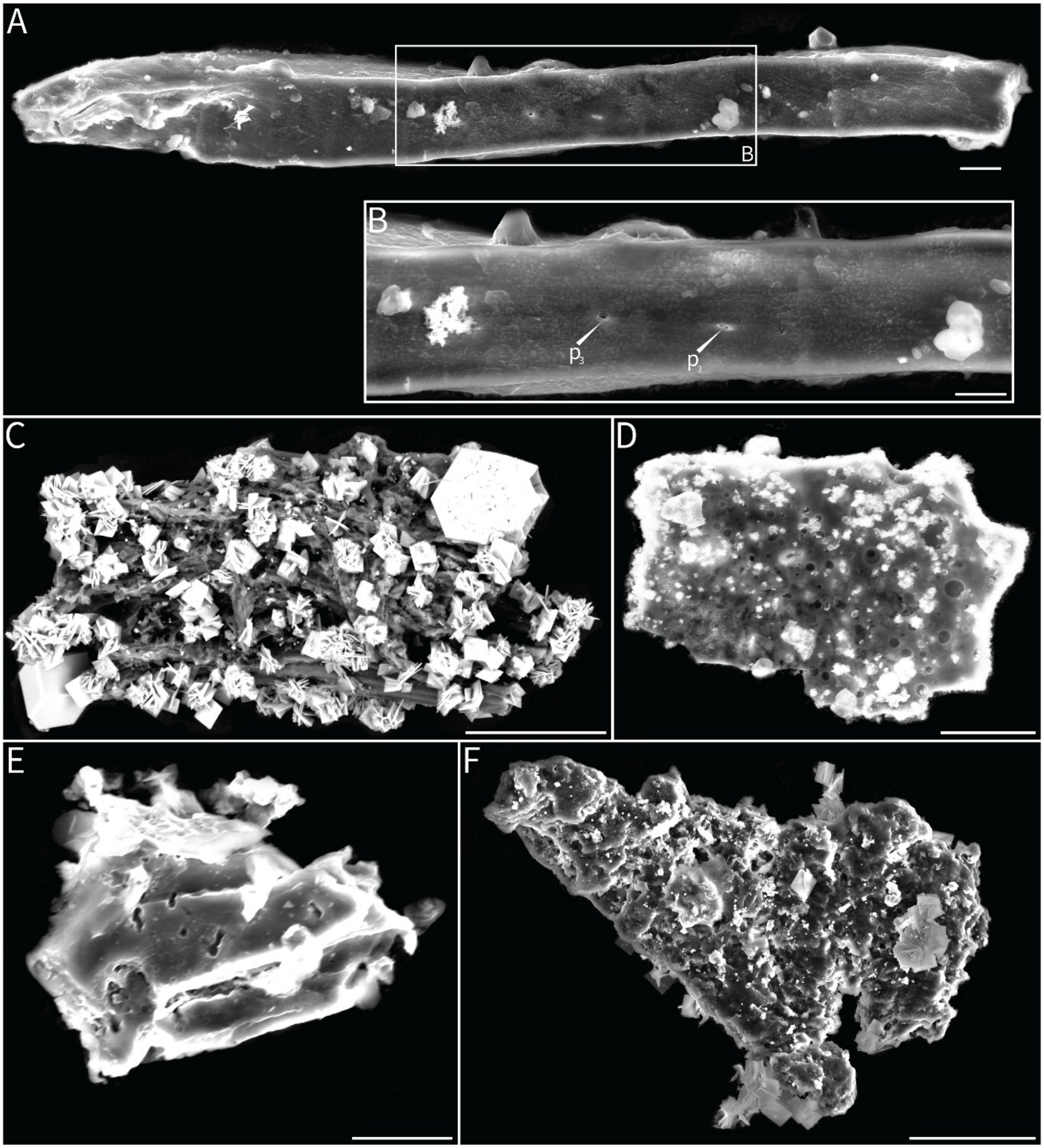


FIG. S7. **Amorphous particles lacking primary cellular structure, not interpreted as charcoal, from the Upper Ordovician Borrowdale Volcanic Group.** (A) Smooth-walled tubular fragment (SWF-5-05) with a row of inconspicuous pits (B). (C) Vesicular, amorphous fragment (SWF-2-01). (D) Flat sheet with bubble-like blistering (SWF-9-04). (E) Tubular fragment (SWF-7-06). (F) Amorphous particle without discernible cellular structure (SWF-1-11). Scale bars: 50 µm (C), 20 µm (D), 10 µm (A, B, E, F).
